# Facial morphometric shift in Cuban men with Parkinson’s disease: a pilot case–reference study

**DOI:** 10.64898/2026.12.14.773939

**Authors:** Andrys Domínguez, Yoanna Martínez-Díaz, Heydi Méndez-Vázquez, Claudia Camicante, Ivonne Pedroso, Augusto González

## Abstract

Facial morphometry (FM) is a polygenic trait that reflects part of an individual’s genetic architecture. Genes involved in facial development have been associated with neurodegenerative diseases and cancer, suggesting that FM profiles could serve as early risk markers. Here we explore whether patients with Parkinson’s disease (PD) are distributed non-randomly across the morphometric groups of the Cuban population. We compared 290 men with confirmed idiopathic PD (682 ID photographs) born between 1940 and 1960 against a reference of 100,000 Cuban men of the same birth cohort. From 68 Dlib facial landmarks we computed 24 distances normalised by interocular distance, projected them onto the first five principal components of the reference and assigned them to a 5 × 3 grid of cells. After applying quality filters to both groups, the primary analysis included 253 patients (574 photographs). Cases showed a moderate shift toward high PC1 (+0.97; 0.33 standard deviations; *p* = 2.3 × 10^−7^) and low PC2 (−0.37; −0.15 standard deviations; *p* = 0.017). Cell 4 was underrepresented (RR 0.64; 95 % CI 0.48–0.85; *p*_Bonf._ = 0.014) and cell 6 overrepresented (RR 1.35; 95 % CI 1.10–1.65; *p*_Bonf._ = 0.111); the global 15-cell test gave *p* = 0.048. Individual separation was modest (AUC ≈ 0.60). The cell 4 deficit is the most solid finding; the cell 6 excess is consistent but the study lacks the power to confirm it. Sensitivity analyses (per-patient mean scores and all photographs) confirmed the direction and magnitude of the shift; the all-photographs analysis is interpreted descriptively because of pseudoreplication. These preliminary results support the working hypothesis but do not yet constitute a diagnostic tool.

## 1 Introduction

Facial morphometry (FM) is a highly heritable polygenic trait that reflects part of an individual’s genetic architecture [1]. Dozens of genes shape the face during embryonic development, so the resulting morphology can be read as a visible readout of the underlying genome. This genetic link also connects the face to disease. Most relevant here, *PRKN* –the most common genetic cause of autosomal-recessive Parkinson’s disease (PD) and a key regulator of mitophagy–appears among the genes that determine facial height [1, 2]. A genome-wide association study of facial morphology in 2,187 European individuals identified a variant in PRKN (rs9456748) associated with facial height at genome-wide significance [3]. This direct molecular bridge between a PD gene and facial morphology provides the strongest single justification for the working hypothesis of this study: if pleiotropic variants shape both the face and disease risk, then individuals sharing a disease-relevant genotype should tend to share a morphometric profile. These observations have motivated the hypothesis that FM could serve as an early risk marker for late-onset diseases [4]. Consistent with this hypothesis, static facial shape has been associated with Alzheimer’s disease biomarkers in the general population, where a comparison of 47 Alzheimer cases against 169 unaffected controls detected significant shape differences after adjusting for age and facial size [5].

The clinical literature on PD and the face has, however, developed along a largely separate track. The dominant facial phenotype studied in PD is *hypomimia*—reduced facial expressivity, or facial masking—which affects up to 90 % of patients and is linked to impaired emotion recognition and reduced quality of life [2]. Quantitative video and AI-based analyses have shown that hypomimic features can distinguish PD patients from controls with moderate accuracy (AUC *≈* 0.78 for facial-expression items) [6], and that facial features correlate with non-motor symptoms such as sialorrhea [7]. This body of work is clinically important, but it measures *dynamic facial movement* (expression, motion, variability) rather than *static facial structure* (shape, proportions). Hypomimia is a state-dependent, medication-responsive motor symptom; it does not speak to the developmental, genetically anchored morphology that FM captures.

A smaller but directly relevant set of studies has examined static craniofacial structure in PD. Fujikawa et al. reported altered cranial geometry in PD patients compared with controls, with significant differences in cephalic index [8]. This is, to our knowledge, the closest precedent for the present work: it suggests that PD is associated with measurable structural variation in the skull and face, not only with movement abnormalities. However, that study used CT-based cranial geometry in a Japanese sample of 36 PD patients, a different imaging modality, population, and anatomical scale from the present ID-photograph-based morphometric approach. No study, to our knowledge, has tested whether PD cases distribute non-randomly across a population-based facial morphometric reference in a Latin American or Caribbean population.

Our group established the first population-based FM profile for Cuban men from 200,000 individuals born in two cohorts (1940–1960 and 1961–1980) and demonstrated measurable morphometric differences between them [4]. Comparing PD patients against this reference answers a simple question: do the cases distribute randomly across the morphometric groups, or do they concentrate in some of them? PD is a multifactorial disease with genetic and environmental determinants [2, 9], and its non-motor features—constipation, hyposmia, REM sleep behaviour disorder—can precede motor onset by years [10]. If a morphometric subgroup with higher risk exists, it could become a low-cost, non-invasive screening layer to be combined with these clinical and prodromal markers. This paper reports a pilot case–reference study restricted to the 1940–1960 cohort. Its aim is to quantify the distribution of PD cases across the 15 morphometric cells of the reference and to compare it with the distribution expected under the null hypothesis of random allocation. We present preliminary results, with emphasis on effect size, uncertainty and statistical power.

## 2 Materials and methods

### 2.1 Reference population

The reference comprises 200,000 Cuban men with frontal ID photographs, in two birth cohorts: 1940–1960 and 1961–1980 (100,000 per cohort). The morphometric profile of this population was characterised previously [4]. For this study we used the 1940–1960 cohort, which matches the age of the cases. Of the 100,000 images, 98,302 had complete Dlib landmarks and 91,722 passed the quality filters. The reference is pseudonymised and contains no direct identifiers.

### 2.2 Parkinson’s disease cases

We included 290 men with confirmed idiopathic PD according to the United Kingdom Brain Bank criteria, born between 1940 and 1960, with frontal ID photographs available in the national database. We excluded atypical parkinsonian syndromes, a history of craniofacial trauma or surgery, and images of insufficient quality for landmark extraction. The initial set contained 682 photographs; 17 had no usable landmarks and 4 patients had only that photograph, so the analysis started from 665 photographs of 286 patients. After applying the quality filters to the cases, 574 photographs of 253 patients remained.

The photographs are of the same type and were processed exactly as the reference: frontal ID images with stable head pose and facial expression. The protocol was approved by the Ethics Committee of the International Center for Neurological Restoration (CIREN); a waiver of informed consent was requested for the retrospective use of existing images and anonymised data.

### 2.3 Image processing and morphometric features

We detected 68 facial landmarks with the Dlib library [11, 12]. We applied the two quality filters described in the protocol: a symmetry coefficient *s* = *d*(0, 8)*/d*(16, 8) between 0.90 and 1.10, and a mouth-closure coefficient *m* = *y*_66_*/y*_62_ *<* 1.02. The filters were applied to both the reference and the cases, so that the comparison was symmetric; they act before any projection or comparison, and only images passing them contribute to the densities and to the analyses. The PCA space and the cell edges themselves are the original ones of the reference study (see below); the filtered reference (*n* = 91 722) defines the densities compared across cells.

From the 68 landmarks we computed 24 distances normalised by the interocular distance *d*(36, 45). Nine bilateral pairs each contributed two cross-distances (18 features) and six midline landmarks each contributed one averaged distance (6 features). The resulting vector summarises facial shape and is relatively independent of image size and facial expression.

For the visual summary of the figures we used the landmark configurations directly: within each cell we averaged the 68-point shapes after centring every shape on the interocular midpoint and scaling it by the interocular distance, and drew the mean as a line schematic (chin, eyes, nose and mouth). Each cell panel overlays the mean face of cell 7 (blue) and the mean face of that cell (red), with cell 7 – the most populated cell – used as the common reference, as in the original study figure.

### 2.4 Principal component analysis and cells

A standard scaler and a principal component analysis (PCA) were fitted on the 1940–1960 reference. The first five components explained 86.4 % of the variance; PC1 and PC2 explained 61.7 %. PC1 is dominated by vertical distances between the lower part of the face (chin, mouth) and the eyes, plus nose distances, so higher PC1 corresponds to a proportionally longer lower third of the face. Cells were defined by dividing PC1 into five intervals and PC2 into three, yielding 15 cells; the numbering used is *cell* = *i*_*x*_*·*3+*i*_*y*_. Cases were projected onto the original scaler and PCA without refitting the space. This preserves the comparison with the reference study and prevents the partition from adapting to the cases.

### 2.5 Statistical analysis

The unit of inference was the patient, not the photograph. For the primary analysis we used the earliest photograph that passed the filters of each patient (*n* = 253). As sensitivity analyses we used the mean scores of all photographs of each patient and all photographs as independent observations (*n* = 574); the latter is interpreted descriptively only, because it introduces pseudoreplication.

For each cell we computed the reference and case densities per 1000 individuals. The frequency ratio is defined as

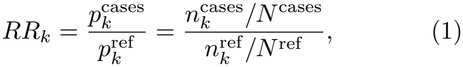

where 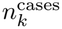 is the number of cases in cell *k, N* ^cases^ the total number of cases, 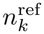 the number of reference individuals in cell *k* and *N* ^ref^ the total number of reference individuals. In this case-reference design, *RR*_*k*_ is an observed/expected frequency ratio, not a cumulative incidence nor an absolute risk; it expresses the relative excess or deficit of cases in cell *k* with respect to the reference. We computed its 95 % confidence interval (CI) and an exact binomial test. Bonferroni correction was applied over the 15 cells (*α* = 0.0033). The global goodness-of-fit test was evaluated by Monte Carlo simulation with 200,000 replicates, because 9 of the 15 cells had an expected frequency below 5. Proportion CIs were computed with Wilson’s method [13]. For the continuous analysis we compared the means of PC1 and PC2 with Welch’s *t*-test and computed the effect size in standard deviations of the reference. Individual discrimination was summarised by the area under the ROC curve (AUC). Power was estimated with a normal approximation for a two-sided binomial test with Bonferroni correction, in two forms: the power attained for the observed RR of each cell, and the minimum RR detectable with 80 % power given the sample size. The full expressions for estimators, intervals, tests and power are given in Appendix A. Analyses were performed in Python with NumPy, pandas, SciPy, scikit-learn and Matplotlib; code and aggregated tables are available at https://github.com/AndrysDM/facial-morphometry-pd.

## 3 Results

### 3.1 Reference profile

The filtered reference comprised 91,722 images. Cells 3, 4, 6 and 7 held 91 % of the population; cell 7 was the most frequent (340.5 per 1000), followed by cell 4 (241.0 per 1000) and cell 6 (199.5 per 1000). Cells 2, 11, 12 and 14 held fewer than 80 individuals each. This distribution is the baseline against which the cases were compared.

### 3.2 Case characteristics

We analysed 290 patients and 682 photographs. Mean age at photograph was 64.95 years (range 51.6–82.2), slightly higher than in the reference (63.54 years; range 51.7–80.8). The symmetry and mouth-closure filters were passed by 97.71 % and 95.53 % of the reference, versus 93.83 % and 92.18 % of the cases. Median interocular distance was 129.0 px in cases and 128.0 px in the reference; the variability of the 24 distances was comparable (case/reference standard deviation ratio: median 1.04; range 0.90–1.15). Overall, case quality was somewhat lower but compatible with the reference.

### 3.3 Cell distribution

Figure 1 and Table 1 summarise the primary comparison. The global 15-cell test was borderline significant (*χ*^2^ = 32.10; *p* = 0.048); inspection of individual cells showed the most solid finding in the deficit of cell 4: 39 observed cases versus 61.0 expected (RR 0.64; 95 % CI 0.48–0.85; *p*_Bonf._ = 0.014). Cell 6 showed a consistent excess: 68 cases versus 50.5 expected (RR 1.35; 95 % CI 1.10–1.65; *p*_Bonf._ = 0.111). Cell 9 was also elevated (12 versus 6.1; RR 1.96; 95 % CI 1.13–3.41), although with a wide CI and without significance after correction, as expected under multiplicity: an RR near 2 in a low-density cell is what chance produces when 15 cells are inspected. The per-cell tests are secondary and exploratory; only the global test addresses the primary question of overall departure from random allocation.

**Table 1:** Distribution of the 1940–1960 reference population and PD cases across the 15 morphometric cells. Ref.: reference density per 1000 individuals (*n* = 91 722). Cases: density per 1000 individuals (*n* = 253). RR: observed/expected frequency ratio (not incidence) with 95 % CI. *p*_Bonf._: *p* value corrected by Bonferroni over 15 cells. Power: approximate power for the observed RR. One photograph per patient (the earliest photograph passing the filters).

| Cell | Ref./1000 | Cases/1000 | RR (95 % CI) | *p*<sub>Bonf.</sub> | Power |
|---|---|---|---|---|---|
| 0 | 3.92 | 0.0 | not estimable (—) | 1.000 | — |
| 1 | 7.81 | 0.0 | not estimable (—) | 1.000 | — |
| 2 | 0.10 | 0.0 | not estimable (—) | 1.000 | — |
| 3 | 133.29 | 102.8 | 0.77 (0.54–1.11) | 1.000 | 0.09 |
| 4 | 241.02 | 154.2 | 0.64 (0.48–0.85) | 0.014 | 0.81 |
| 5 | 1.93 | 0.0 | not estimable (—) | 1.000 | — |
| 6 | 199.47 | 268.8 | 1.35 (1.10–1.65) | 0.111 | 0.33 |
| 7 | 340.54 | 367.6 | 1.08 (0.92–1.27) | 1.000 | 0.02 |
| 8 | 3.11 | 0.0 | not estimable (—) | 1.000 | — |
| 9 | 24.18 | 47.4 | 1.96 (1.13–3.41) | 0.352 | 0.12 |
| 10 | 42.31 | 55.3 | 1.31 (0.79–2.18) | 1.000 | 0.02 |
| 11 | 0.63 | 0.0 | not estimable (—) | 1.000 | — |
| 12 | 0.63 | 4.0 | 6.25 (0.87–44.95) | 1.000 | 0.02 |
| 13 | 1.01 | 0.0 | not estimable (—) | 1.000 | — |
| 14 | 0.03 | 0.0 | not estimable (—) | 1.000 | — |

Cells 0–2, 5, 8, 11, 13 and 14 contain no cases; cell 12 contains one. RR and CI are not informative when there are no cases.

**Figure 1:**
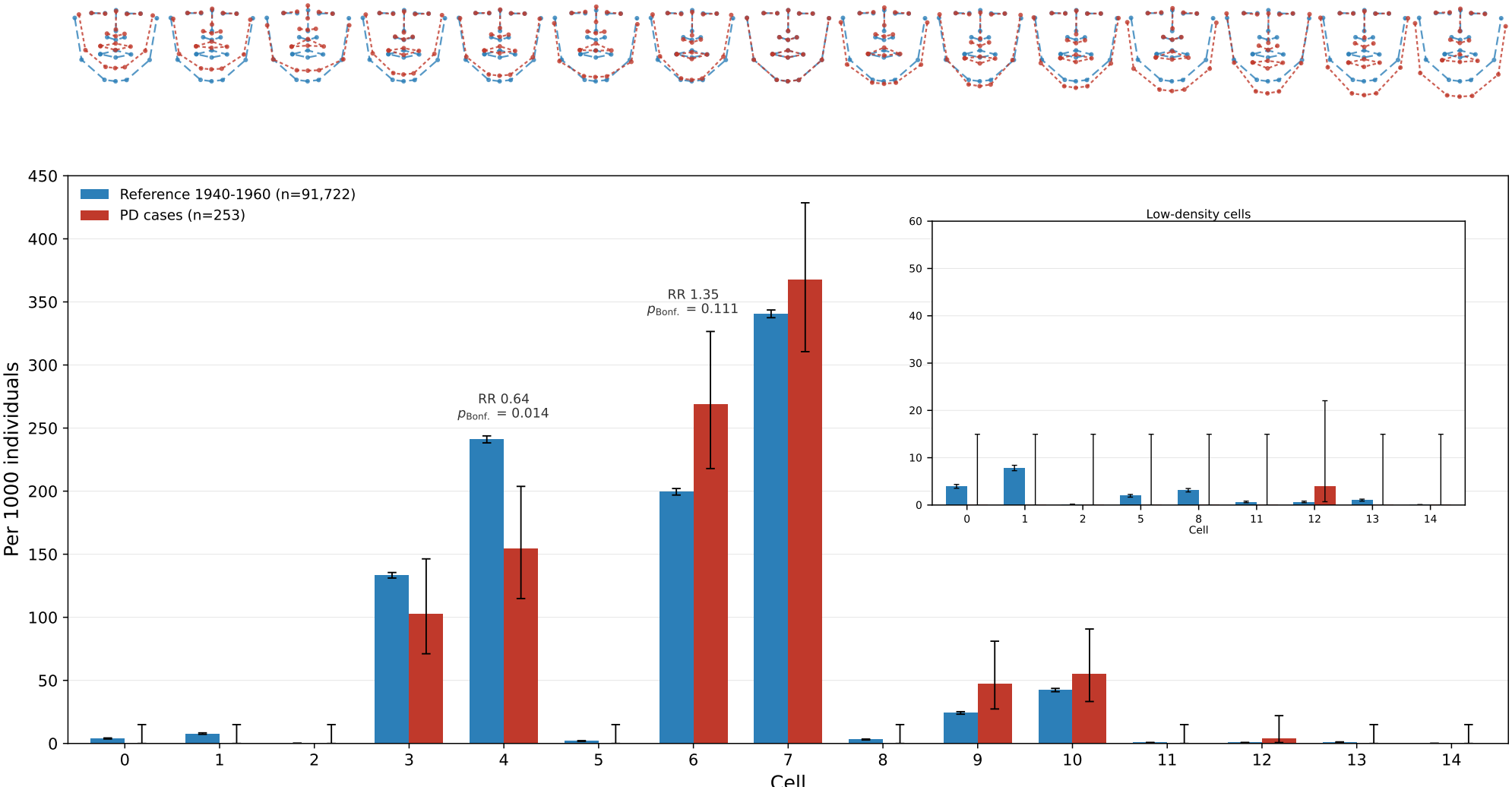
Distribution of the 1940–1960 reference population and PD cases across the 15 morphometric cells. Blue bars: reference (*n* = 91 722); red bars: cases (*n* = 253, one photograph per patient). Error bars are Wilson 95 % CIs. Above the axes, each cell shows mean facial shapes of the reference population as dashed line schematics of the 68 landmarks (chin, eyes, nose and mouth) aligned on the interocular midpoint and scaled by interocular distance: in every panel the mean face of cell 7 (blue) is drawn as the common reference, and the mean face of that cell (red) is overlaid on top of it. The inset zooms into the low-density cells (0–60 per 1000), where the reference CIs are visible. Cell 4 is underrepresented among cases (RR 0.64; *p*_Bonf._ = 0.014) and cell 6 overrepresented (RR 1.35; *p*_Bonf._ = 0.111).

Power for the observed RR was 0.81 in cell 4, 0.33 in cell 6 and 0.12 in cell 9. The study is therefore well sized to detect the cell 4 deficit, but not to confirm a moderate excess in medium-density cells. Figure 1 shows that the reference CIs are very narrow (*n* = 91 722) while the case CIs reflect the uncertainty of 253 patients; the inset zooms into the low-density cells. The mean face schematics illustrate the morphometric meaning of the grid: cells to the right correspond to relatively longer lower faces (high PC1) and cells to the left to shorter ones, and the mean face of every cell (red) is shown against the common cell 7 reference (blue) so the shape gradient across the grid is directly visible.

### 3.4 Continuous shift

The continuous analysis was more powerful than the cell analysis. Mean PC1 in cases was 0.97 (95 % CI 0.62–1.34), an effect of 0.33 standard deviations (*p* = 2.3 × 10^−7^). Mean PC2 was −0.37 (95 % CI −0.66 to −0.07), an effect of −0.15 standard deviations (*p* = 0.017). The AUC was 0.60 for PC1 and 0.54 for PC2, indicating a moderate population shift but limited individual separation. Figure 2 shows the cases over the reference in the PC1–PC2 plane.

**Figure 2:**
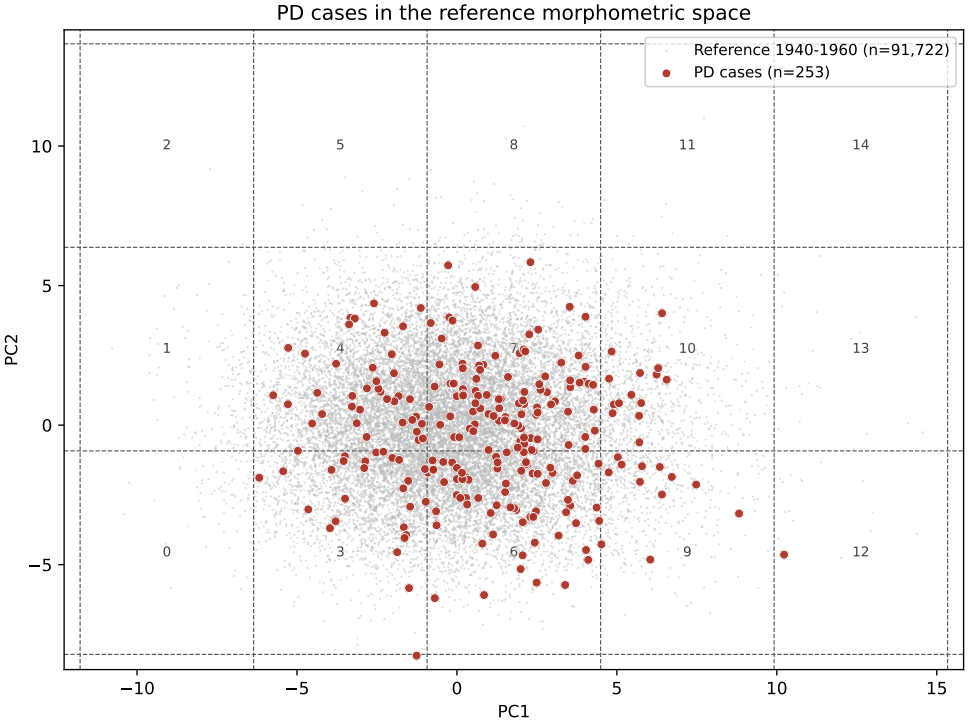
PD cases (red) over the 1940–1960 reference distribution (grey) in the PC1–PC2 plane. Dashed lines delimit the 15 cells. The shift of cases toward higher PC1 and lower PC2 explains the deficit in cell 4 and the excess in cell 6.

### 3.5 Sensitivity and power

Table 2 summarises the sensitivity analyses with all three calculations complete: continuous shift (PC1 and PC2), cell distribution and power. The cell 4 deficit was stable with and without filters (RR 0.64 versus 0.60) and across the different ways of aggregating the photographs (RR 0.64, 0.56 and 0.66). The cell 6 excess increased when averaging each patient’s scores (RR 1.47; *p*_Bonf._ = 0.006) and when using all photographs (RR 1.35; *p*_Bonf._ = 0.001), although in the latter case the *p* value is inflated by pseudoreplication.

**Table 2:** Sensitivity of the primary result to the unit of analysis, with the three calculations complete for each way of aggregating the photographs. PC1 and PC2: mean difference from the reference with 95 % CI, effect in standard deviations of the reference and *p* value of Welch’s *t*-test. RR: relative risk of cell 4 (deficit) and cell 6 (excess) with 95 % CI and Bonferroni-corrected *p* value. Power: approximate power for the observed RR in cells 4 and 6.

|  | First photo<br>(*n* = 253) | Mean PCs<br>(*n* = 253) | All photos<br>(*n* = 574) |
|---|---|---|---|
| PC1: difference (95 % CI) | 0.98 (0.62 to 1.34) | 1.10 (0.75 to 1.45) | 1.09 (0.84 to 1.33) |
| PC1: effect (SD) | 0.33 | 0.37 | 0.36 |
| PC1: *p* | 2.3 × 10<sup>−7</sup> | 2.2 × 10<sup>−9</sup> | 4.9 × 10<sup>−17</sup> |
| PC2: difference (95 % CI) | −0.36 (−0.66 to −0.07) | −0.41 (−0.70 to −0.13) | −0.14 (−0.34 to 0.06) |
| PC2: effect (SD) | −0.15 | −0.17 | −0.06 |
| PC2: *p* | 0.017 | 0.004 | 0.170 |
| AUC | 0.60 | 0.61 | 0.61 |
| Cell 4: RR (95 % CI) | 0.64 (0.48–0.85) | 0.56 (0.41–0.76) | 0.66 (0.55–0.79) |
| Cell 4: *p*<sub>Bonf.</sub> | 0.014 | 0.001 | < 0.001 |
| Cell 6: RR (95 % CI) | 1.35 (1.10–1.65) | 1.47 (1.21–1.78) | 1.35 (1.17–1.54) |
| Cell 6: *p*<sub>Bonf.</sub> | 0.111 | 0.006 | 0.001 |
| global test *p* (Monte Carlo) | 0.048 | 0.031 | 0.001 |
| Power: cell 4 / cell 6 | 0.81 / 0.33 | 0.98 / 0.62 | 0.99 / 0.78 |

The *p* values and powers of the all-photographs analysis assume independence between observations; this assumption does not hold because there are up to 8 photographs per patient, so they are inflated and the analysis is interpreted descriptively only.

The continuous shift persisted in all three analyses. With per-patient mean scores, PC1 was +1.10 (95 % CI 0.75 to 1.45; 0.37 SD; *p* = 2.2 × 10^−9^) and PC2 −0.41 (95 % CI −0.70 to −0.13; −0.17 SD; *p* = 0.004), with AUC 0.61. With all photographs, PC1 was +1.09 (95 % CI 0.84 to 1.33; 0.36 SD; *p* = 4.9 × 10^−17^) and PC2 −0.14 (95 % CI −0.34 to 0.06; −0.06 SD; *p* = 0.170), with AUC 0.61. The direction and magnitude of the effect are therefore the same as in the primary analysis; what changes is the uncertainty, because photographs of the same patient are not independent. The complete cell tables for both analyses are shown in Tables S1 and S2 of the supplementary material.

Power for the observed RR increased with the number of observations: 0.99 and 0.78 for cells 4 and 6 with 574 photographs, versus 0.81 and 0.33 with 253 patients. This increase reflects the pseudoreplication, since power is computed assuming independent observations; the *p* values of the all-photographs analysis are inflated for the same reason and are therefore interpreted descriptively only. Analysis with InsightFace, a different landmark detector, replicated the direction of the effect in PC1 (+0.20 standard deviations; *p* = 3.7 × 10^−6^), with smaller magnitude.

Age at photograph, photograph year and face size did not explain the shift. Cases were 1.4 years older; the age–PC1 correlation in the reference was −0.07, and adjusting for interocular distance increased the PC1 residual to +1.42. The shift persisted when restricting the primary analysis to photographs taken in 2012–2020 (*n* = 250 patients; PC1 +0.98, 0.33 SD).

With 253 patients, the minimum RR detectable at 80 % power was 1.75, 1.47, 1.55 and 1.35 for cells 3, 4, 6 and 7, respectively. These values are clearly higher than those of the previous simulation with 1000 cases (1.34, 1.23, 1.26 and 1.17). The current sample size allows detection of the cell 4 deficit, but not of an excess of 1.35 in cell 6. The original target of 800–1200 cases is still required for the confirmatory analysis.

## 4 Discussion

The main finding of this pilot study is a moderate shift of PD patients toward high PC1 and low PC2, which translates into a deficit of cases in cell 4 and an excess in cell 6. The effect is consistent across different ways of aggregating the photographs and across two landmark detectors, but its magnitude is modest: the AUC of PC1 is 0.60, so individual separation is limited. It is therefore a population-level phenomenon, not a diagnostic test.

The cell 4 deficit is the most solid finding. It survives Bonferroni correction, persists with and without filters, and has a power of 0.81 for the observed RR. Cell 4 is one of the most frequent groups in the reference (24.1 %), so a 36 % deficit among cases is relevant at the population level. The cell 6 excess points in the complementary direction (RR 1.35), but the power for that effect is only 0.33 with 253 patients; the lack of significance after Bonferroni must not be read as absence of effect, but neither should it be read as confirmation. The primary analysis leaves cell 6 suggestive, not established.

PC1 is dominated by vertical distances between the lower part of the face (chin, mouth) and the eyes, plus the nose. A positive shift is compatible with a relatively longer lower third of the face. Such a trait has a developmental basis and has been linked to genetic variants that also participate in neurodegenerative processes [2, 3]. Under this interpretation, the observed shift would not be a direct effect of the disease on the face but the visible correlate of a shared genetic architecture: pleiotropic variants that shape facial morphology also act in the pathways implicated in PD, so a genetic correlation between the face and the disease is expected, and individuals carrying a disease-relevant genotype would tend to share a morphometric profile. The finding is therefore compatible with a genetic correlation between facial morphology and PD, but it is only an indirect and ecological observation: with no genetic data we cannot separate pleiotropy from population structure or other confounding, and no causal claim can be made. Comparison with the literature remains indirect: to our knowledge there are no FM–PD case-reference studies in Latin American populations, and previous work has focused on population characterisation [4]. Our result is compatible with the working hypothesis but does not prove it.

A limitation that deserves separate treatment is the interpretation of race and ancestry. The reference is characterized by self-defined racial category (66% white, 20% mixed, 13% black), not by genetic ancestry. In a trihybrid population such as the Cuban one, self-defined race correlates only partially with genetic ancestry and is mediated by social factors; it is therefore not a direct measure of population genetic structure. This is not a purely theoretical concern: the GP2 multi- ancestry study, with 99,783 individuals from 11 ancestries, showed that the frequency and spectrum of risk variants in genes such as GBA1, LRRK2 and PRKN vary substantially across ancestries, and that even variants common in one population may be rare or absent in another [14]. This has two consequences. First, the facial morphometric marker is not ancestrally neutral: PC1 and PC2 capture part of the population structure, so a shift in PC1 may partly reflect differences in ancestral composition between cases and reference. Second, because skin colour is not available for the cases, we cannot determine whether the observed shift reflects (i) an effect of the disease, (ii) differences in ancestral composition between cases and reference, or (iii) differences in social composition correlated with facial phenotype. Stratified analyses by self-defined category in the reference would bound the compositional component, but the definitive separation will require ancestry markers in a subsample of cases and controls. Until then, the finding should be read as a population association not adjusted for ancestry, not as an effect of the disease per se.

One important observation is that the difference between the two reference cohorts is larger in PC3 (*d* = −0.58) than the shift of the cases in PC1 (*d* = +0.33). The comparison must therefore be made within the same birth cohort; comparing 1940–1960 cases against the 1961–1980 reference could produce a cohort effect larger than the disease effect. This study used the 1940–1960 reference, which is the appropriate one.

From a practical standpoint, the value of FM is unlikely to lie in stand-alone classification. An AUC of 0.60 is insufficient for individual screening, and with a prevalence of PD of the order of 1–2 % in men of this age, the positive predictive value of any single threshold would be low. The realistic role of FM is as an *incremental variable in a combined model*: added to age, family history and prodromal features (constipation, hyposmia, REM sleep behaviour disorder), a marker with a small but independent effect could improve discrimination modestly. Under a binormal approximation, a marker with *d* = 0.33 and near-zero correlation with the clinical score would add roughly +0.03 to the AUC of a clinical model with AUC 0.65–0.78, an increment that is small but not negligible for a variable derived from an existing ID photograph at essentially zero marginal cost. Testing this hypothesis requires fitting a clinical base model (M0) and a combined model (M1 = M0 + PC1 + PC2), and reporting ΔAUC, NRI and IDI with bootstrap confidence intervals. With 253 cases this analysis would be exploratory only, and we present it as the next step rather than as a result.

The strengths of the study include the size of the reference (91,722 images after filters), the use of ID photographs under stable conditions, a reproducible pipeline with quality control, symmetric filter application, per-patient analysis to avoid pseudoreplication, and verification with a second detector. The comparison with the reference is direct because the PCA space and the cell edges are those of the previous study.

The limitations are equally clear. The sample size (253 patients) is insufficient to confirm the cell 6 excess and to estimate low-density cells precisely. The study is retrospective and includes no genetic data or biomarkers, so causality cannot be established. The symmetry and mouth-closure filters do not replace a full pose or expression control, although ID photographs are relatively stable. The effect is modest and requires external validation. The RR used is an observed/expected frequency ratio, not an incidence; its interpretation is relative to the reference and does not allow absolute risk estimates. Finally, the ancestry limitation discussed above is, in our view, the most important threat to the validity of the finding, more than statistical power, because it cannot be addressed by enlarging the sample alone.

## 5 Conclusions

Patients with PD from the 1940–1960 cohort show a moderate shift toward high PC1 and low PC2 in the morphometric space of the Cuban reference. The cell 4 deficit is the most solid result; the cell 6 excess is suggestive but the study lacks the power to confirm it. The signal is not explained by age, photograph year or face size, and it replicates in direction with a second landmark detector. The magnitude, however, is modest (AUC *≈* 0.60): this is a population-level association, not a diagnostic tool.

Two consequences follow. First, the finding supports the working hypothesis that facial morphometry carries information relevant to PD, but it does not demonstrate a genetic correlation: the design cannot separate pleiotropy from ancestral or social composition, and the reference is characterized by self-defined race rather than genetic ancestry. Second, the practical value of FM, if any, will come from its use as an incremental variable in a combined model with clinical and prodromal predictors, not from stand-alone classification. Testing that hypothesis, together with the measurement of ancestry in a subsample and the expansion to 800–1200 cases, defines the next stage of this work.

## Declarations

## Ethics approval

The protocol was submitted to the Ethics Committee of the International Center for Neurological Restoration (CIREN). A waiver of informed consent was requested for the retrospective use of existing photographs and anonymised data, with minimal risk.

## Data availability

Aggregate data, tables and analysis code are available at https://github.com/AndrysDM/facial-morphometry-pd. Raw data and identifiers are not public for privacy reasons.

## Author contributions

Conceptualization: C.C., I.P., A.G. Methodology: A.D., Y.M., H.M., A.G. Data collection and curation: A.D., Y.M., H.M. Data analysis: A.D., Y.M., A.G. Writing – original draft: A.D. Writing – review and editing: All authors. All authors reviewed and approved the final version.

## Acknowledgements

We thank CIREN, CENATAV and ICIMAF for data access and institutional support.

**Appendix A. Definitions and formulas**

### A.1. Notation

- *N* ^ref^: reference images of the 1940–1960 cohort after the filters.
- 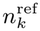: reference images in cell *k*.
- 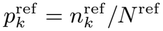.
- *N* ^cases^: patients in the primary analysis (*n* = 253).
- 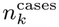: cases in cell *k*.
- 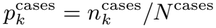.
- *z*_1−*α/*2_: normal quantile; 1.96 for 95 %.
- Φ: standard normal distribution function.

### A.2. Frequency ratio and interval

The frequency ratio of cell *k* is

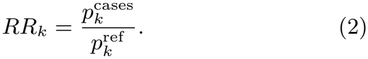

Its variance on the log scale is approximated by

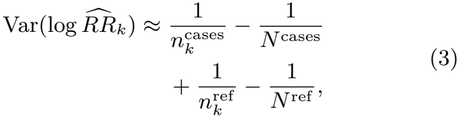

and the 95 % CI is

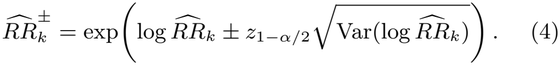

### A.3. Wilson interval

For a proportion 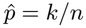, the 95 % Wilson interval is

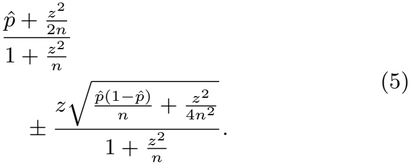

### A.4. Exact binomial test and Bonferroni

Let *P*_*k*_ be the probability of the observed value under 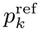:

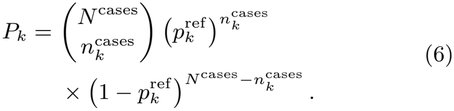

The two-sided exact *p* value is

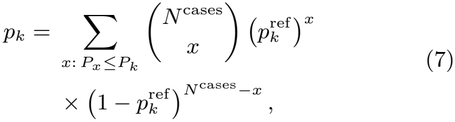

where *P*_*x*_ is defined analogously for each *x*. The Bonferroni correction over 15 cells is

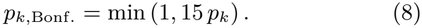

### A.5. Monte Carlo global test

With 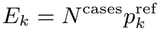, the statistic is

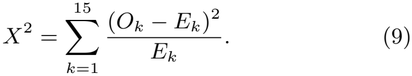

We simulate *B* = 200 000 samples *O*^(*b*)^ *∼* Multinomial(*N* ^cases^, **p**^ref^), compute 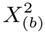 for each, and

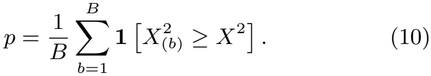

### A.6. Power

For an alternative *p*_1_ = *r p*_0_, with *r* the RR under the alternative,

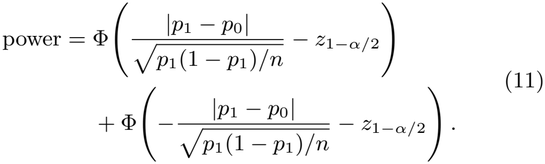

### A.7. Continuous comparison

Welch’s statistic is

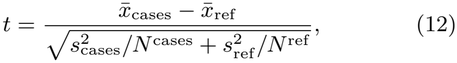

the effect size is

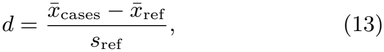

and the AUC is estimated by

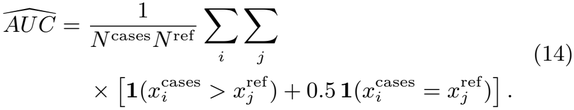

### A.8. PCA projection and cells

With the mean *µ*_*j*_ and standard deviation *σ*_*j*_ of the reference scaler,

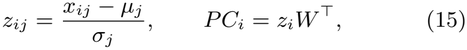

where *W* is the 5 × 24 component matrix. The cell is obtained with

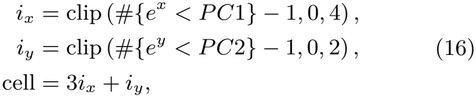

where #*{·}* counts the edges smaller than the value.

### A.9. Distances and filters

For each equivalent pair (*l*_1_, *l*_2_),

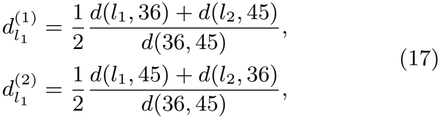

and for each symmetric landmark *l*,

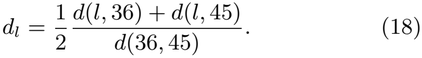

The quality filters are

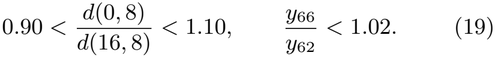

These expressions match the implementations in `src/landmarks/stats.py`, `features.py`, `reference.py` and `cases.py`.

## Supplementary material

**Figure S1:**
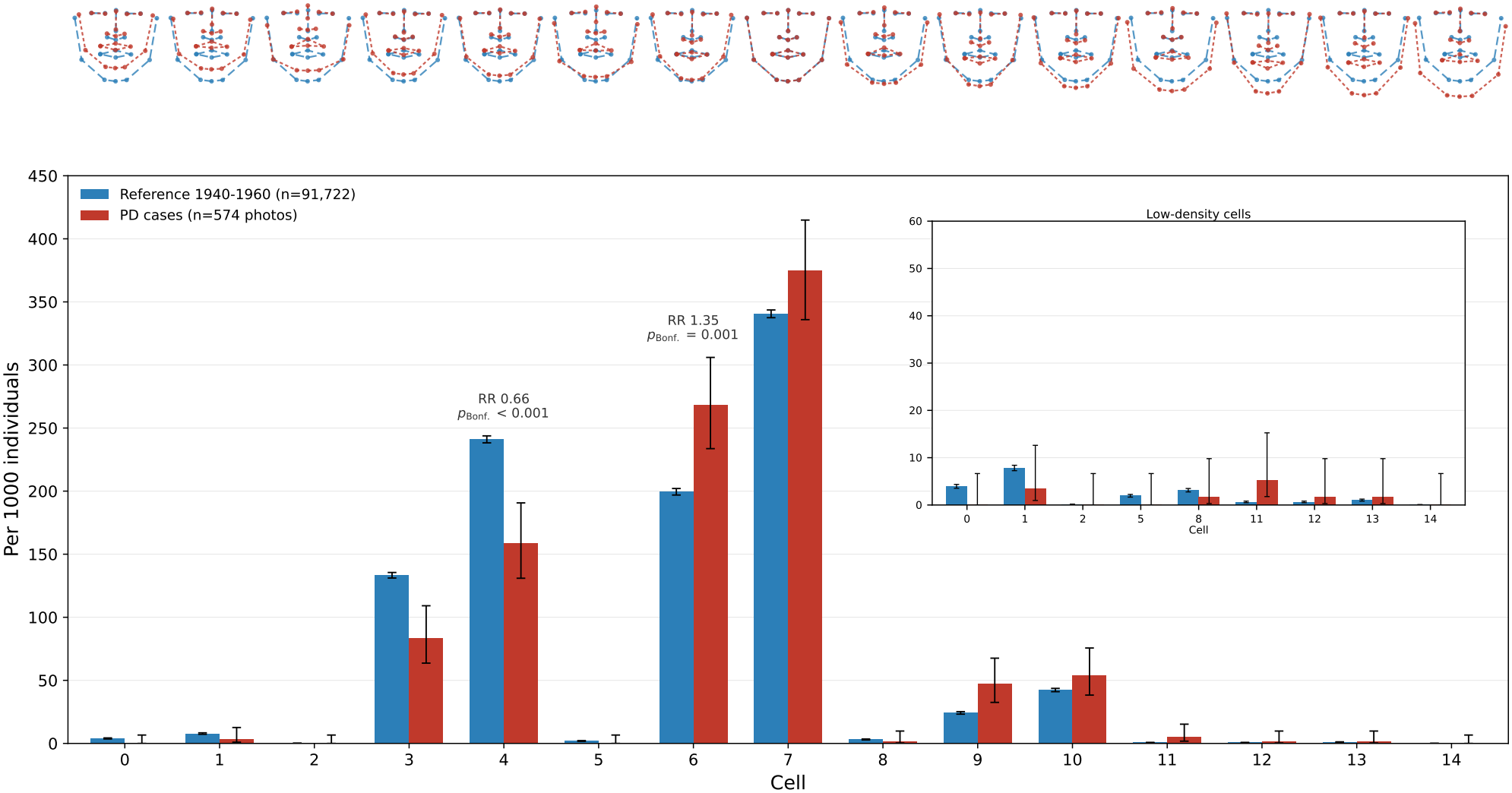
Sensitivity analysis with all photographs passing the filters (*n* = 574). Same comparison as Figure 1; the face schematics above the axes are identical to those of Figure 1 (they summarise the reference population). The *p* values of this analysis are inflated by pseudoreplication and must not be used for inference.

**Figure S2:**
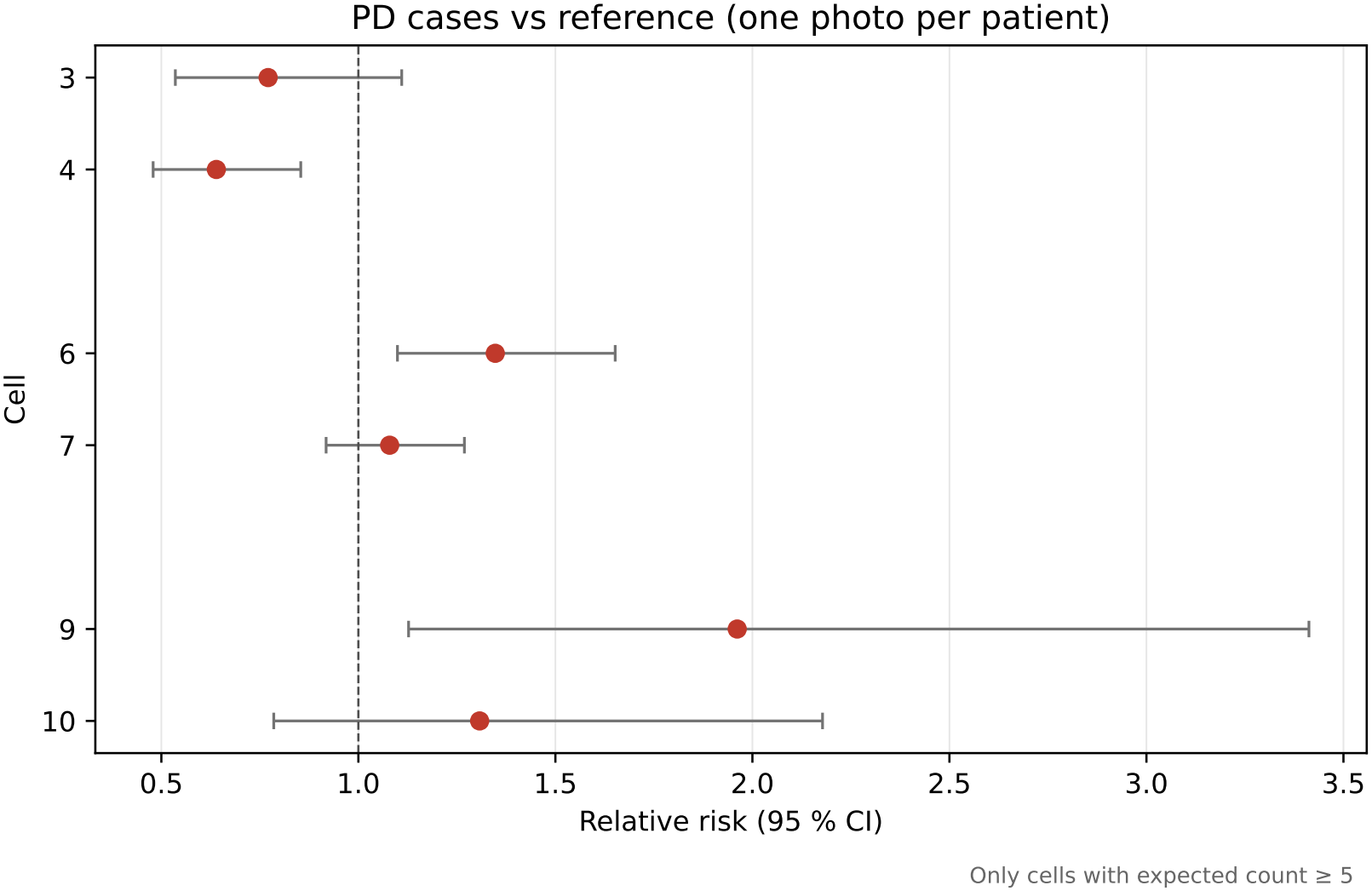
Relative risk per cell with 95 % CI for the primary analysis (one photograph per patient, *n* = 253). Only cells with expected count *≥* 5 are shown; the dashed line marks RR = 1.

**Table S1:** Cell distribution of the all-photographs analysis (*n* = 574). Ref.: reference density per 1000 individuals (*n* = 91 722). Cases: density per 1000 individuals. RR: observed/expected frequency ratio with 95 % CI. *p*_Bonf._: *p* value corrected by Bonferroni over 15 cells. Power: approximate power for the observed RR.

| Cell | Ref./1000 | Cases/1000 | RR (95 % CI) | *p*<sub>Bonf.</sub> | Power |
|---|---|---|---|---|---|
| 0 | 3.92 | 0.0 | not estimable (—) | 1.000 | — |
| 1 | 7.81 | 3.5 | 0.45 (0.11–1.78) | 1.000 | 0.12 |
| 2 | 0.10 | 0.0 | not estimable (—) | 1.000 | — |
| 3 | 133.29 | 83.6 | 0.63 (0.48–0.82) | 0.004 | 0.91 |
| 4 | 241.02 | 158.5 | 0.66 (0.55–0.79) | < 0.001 | 0.99 |
| 5 | 1.93 | 0.0 | not estimable (—) | 1.000 | — |
| 6 | 199.47 | 268.3 | 1.35 (1.17–1.54) | 0.001 | 0.78 |
| 7 | 340.54 | 374.6 | 1.10 (0.99–1.22) | 1.000 | 0.11 |
| 8 | 3.11 | 1.7 | 0.56 (0.08–3.99) | 1.000 | 0.02 |
| 9 | 24.18 | 47.0 | 1.95 (1.34–2.82) | 0.022 | 0.36 |
| 10 | 42.31 | 54.0 | 1.28 (0.91–1.80) | 1.000 | 0.05 |
| 11 | 0.63 | 5.2 | 8.27 (2.60–26.30) | 0.091 | 0.08 |
| 12 | 0.63 | 1.7 | 2.76 (0.38–19.86) | 1.000 | 0.01 |
| 13 | 1.01 | 1.7 | 1.72 (0.24–12.31) | 1.000 | 0.01 |
| 14 | 0.03 | 0.0 | not estimable (—) | 1.000 | — |

Cells 0, 2, 5 and 14 contain no cases. RR and CI are not informative when there are no cases. Power and *p* values assume independence between photographs; with up to 8 photographs per patient, these values are inflated.

**Table S2:** Cell distribution of the per-patient mean analysis (*n* = 253): PC scores are averaged over all quality-passing photographs of each patient before cell assignment. Notation as in Table S1.

| Cell | Ref./1000 | Cases/1000 | RR (95 % CI) | *p*<sub>Bonf.</sub> | Power |
|---|---|---|---|---|---|
| 0 | 3.92 | 0.0 | not estimable (—) | 1.000 | — |
| 1 | 7.81 | 0.0 | not estimable (—) | 1.000 | — |
| 2 | 0.10 | 0.0 | not estimable (—) | 1.000 | — |
| 3 | 133.29 | 90.9 | 0.68 (0.46–1.01) | 0.772 | 0.28 |
| 4 | 241.02 | 134.1 | 0.56 (0.41–0.76) | 0.001 | 0.98 |
| 5 | 1.93 | 0.0 | not estimable (—) | 1.000 | — |
| 6 | 199.47 | 292.5 | 1.47 (1.21–1.78) | 0.006 | 0.62 |
| 7 | 340.54 | 382.7 | 1.13 (0.96–1.32) | 1.000 | 0.06 |
| 8 | 3.11 | 0.0 | not estimable (—) | 1.000 | — |
| 9 | 24.18 | 51.4 | 2.13 (1.25–3.61) | 0.171 | 0.17 |
| 10 | 42.31 | 43.5 | 1.03 (0.58–1.83) | 1.000 | 0.00 |
| 11 | 0.63 | 0.0 | not estimable (—) | 1.000 | — |
| 12 | 0.63 | 4.0 | 6.25 (0.87–44.95) | 1.000 | 0.02 |
| 13 | 1.01 | 0.0 | not estimable (—) | 1.000 | — |
| 14 | 0.03 | 0.0 | not estimable (—) | 1.000 | — |

Cells 0–2, 5, 8, 11, 13 and 14 contain no cases.

